# Using stationary and short-distance traveling eBird checklists to plan repeat waterbird surveys in a tropical mangrove reserve

**DOI:** 10.64898/2026.12.10.772917

**Authors:** Duc-Hoan Huynh, Bui Nguyen The Kiet, Dang Ngoc Hiep, Nguyen Minh Thanh, Luong Thi Thu Thao, Pham Son Bach, Nguyen Dang Hoang Vu, Nguyen Thi Minh Hai, Hoang-Dung Tran

## Abstract

Two bird inventories can agree on the number of species yet point to different priorities for field surveys. We compared 37 stationary and 133 short-distance traveling eBird checklists from Can Gio Mangrove Biosphere Reserve, Vietnam, in 2015–2025. Balancing visits within 15 shared locality-years gave 19 locality-days per set. Expected shorebird richness was 27.8 species on stationary lists and 28.0 on traveling lists. An expected 9.5 species occurred in just one list, fewer than the mean of 11.6 across all 1,024 ways of exchanging checklist labels by locality. Only four locality-days included both types of visit, and all four pairs were sequential. The full archive contained 71 waterbirds among 151 species. Greater Painted-Snipe (*Rostratula benghalensis*) recurred on six dates at a single locality on stationary lists. Bar-tailed Godwit (*Limosa lapponica*) recurred on eight dates at seven localities on traveling lists. These records suggest different follow-up surveys, one tracking the timing of site use and the other comparing sites. The records do not establish which protocol detects more species.

## 1. Introduction

If two inventories contain the same number of shorebird species, would either one suffice to plan the next survey? In a tidal wetland, observers who visit a few hours apart may encounter different birds as feeding grounds become exposed or submerged (Mu and Wilcove 2020). Observers also choose where to go. Local access and uneven effort can shape the records available to a reserve manager (Huang et al. 2023, Backstrom et al. 2025).

A complete eBird checklist includes all species the observer detected and identified. Effort information makes it possible to compare subsets of these records (Kelling et al. 2019, Johnston et al. 2021). Yet two samples can differ in species composition even when taken by the same method. We asked whether the number of shorebirds recorded in only one of two balanced lists at Can Gio was unusual relative to alternative groupings of the same observations. We then examined which records could guide repeat visits.

## 2. Methods

### 2.1 Checklists and sampling units

We used the core, buffer and transition zones of Can Gio Mangrove Biosphere Reserve, southern Vietnam (UNESCO n.d., site VNCa2000). The combined polygon covered 754.53 km^2^ in WGS 84 / UTM zone 48N. From the Vietnam eBird Basic Dataset and Sampling Event Data (EBD_relOct-2026, Cornell Lab of Ornithology 2026), we selected complete checklists inside this boundary from 1 January 2015 to 31 December 2025. We required a valid start time, a duration of 5–180 min and 1–10 observers. We retained stationary visits (P21) and traveling visits (P22) covering more than 0 and at most 1 km.

For shared checklists, we retained the first event identifier in lexicographic order if the date, start minute, protocol and coordinates agreed within the group. We excluded conflicting groups and treated ungrouped events separately. Of 887 checklists in the study area and period, 793 were complete and 244 met the effort, protocol and time criteria. Removing 74 duplicates left 170 events (Table S11). We used approved species records, counting “X” as presence. One event per protocol had no qualifying species and remained in the sampling totals.

For each protocol, we pooled records by eBird locality identifier and calendar date. Each locality-day counted once in the combined inventory even if both protocols were used. We followed eBird/Clements v2026 (Clements et al. 2026) and grouped species by family into shorebirds, other waterbirds including gulls and terns, and other birds (Wetlands International 2018, n.d., Data S2).

### 2.2 Comparing the two lists

Within each locality and year represented in both sets, we drew the smaller of the two locality-day counts from each set independently, without replacement. For a species on f of N locality-days, its probability of being absent from a draw of m days is C(N − f, m)/C(N, m), where C denotes combinations (Colwell et al. 2012). Multiplying across locality-years gave the probabilities of absence from the stationary and traveling lists, qS and qT. Summing 1 − qS over species gave expected stationary richness. Summing (1 − qS)qT gave the expected number unique to the stationary list. We reversed the labels for the traveling list. We used 9,999 draws to summarize variation in the difference in richness (seed 330533, Table S10b).

We added the two expected numbers of unique species to obtain the number expected in exactly one list. At each of the ten shared localities we either kept the original labels or exchanged the two sets for all years together. We recalculated this total for all 1,024 assignments. Reversing all labels gives the same total, leaving 512 mirror pairs. This comparison preserves the sampling quotas within each locality-year. It is a descriptive benchmark because observers chose their visits.

We repeated the comparison after excluding each locality in turn and after balancing within locality, year and month (Table S15). Separately, we paired visits within a locality and year using date windows of 0, 7, 14 and 30 days. For each window we maximized the number of pairs without reusing a locality-day within a set, then minimized date and start-time differences in that order. We checked the effect of limiting start times to within 90 min for the 0-, 14- and 30-day windows (Tables S13–S14).

### 2.3 Selecting species and places to revisit

For species recorded by only one checklist type in the full archive, we counted distinct dates, localities and years. Using the full stationary list as a reference, we restricted travel to 500 m, excluded the most visited traveling locality and applied both restrictions together. We also excluded each traveling locality and each identified contributor in separate analyses, including shared checklists in contributor exclusions (Tables S5, S9 and S12).

To assess how grid placement affected maps of stationary effort, we counted 1-km cells with a stationary record among cells centered inside the reserve. We shifted the grid 500 m along both axes and clipped recorded cells to the boundary. We divided the area shared by the two sets of recorded cells by their combined area to obtain Jaccard overlap (Tables S1–S3). We also compared the eBird inventory with a separate survey of ten 500-m forest transects visited in six rounds from January 2023 to July 2024 (Appendix A).

## 3. Results and discussion

### 3.1 Similar counts, different species

The 37 stationary checklists accounted for 37 locality-days at 19 localities. The 133 traveling checklists accounted for 122 locality-days at 46 localities. Across 155 distinct locality-days, observers recorded 151 species, including 37 shorebirds and 34 other waterbirds (Table 1). The two sets shared 15 locality-years at ten localities, with 21 stationary and 41 traveling locality-days before balancing.

**Table 1.** The 151 species recorded on eligible complete eBird checklists at Can Gio, 2015–2025. Read each column from top to bottom. S denotes shorebirds, W other waterbirds and O other birds. Supplementary Data S2 gives occurrence frequency by protocol.

| **Species 1–51 (group)** | **Species 52–102 (group)** | **Species 103–151 (group)** |
|---|---|---|
| *Acridotheres grandis* O | *Crypsirina temia* O | *Pachycephala cinerea* O |
| *Acridotheres leucocephalus* O | *Dendrocopos analis* O | *Pandion haliaetus* O |
| *Acridotheres tristis* O | *Dendrocygna javanica* W | *Parus cinereus* O |
| *Acrocephalus bistrigiceps* O | *Dicaeum cruentatum* O | *Passer domesticus* O |
| *Acrocephalus orientalis* O | *Dicrurus leucophaeus* O | *Passer flaveolus* O |
| *Actitis hypoleucos* S | *Egretta eulophotes* W | *Passer montanus* O |
| *Aegithina tiphia* O | *Egretta garzetta* W | *Pernis ptilorhynchus* O |
| *Aerodramus fuciphagus* O | *Elanus caeruleus* O | *Phalacrocorax fuscicollis* W |
| *Alcedo atthis* O | *Eurystomus orientalis* O | *Phylloscopus fuscatus* O |
| *Amaurornis phoenicurus* W | *Falco peregrinus* O | *Phylloscopus inornatus* O |
| *Anarhynchus alexandrinus* S | *Ficedula albicilla* O | *Phylloscopus tenellipes* O |
| *Anarhynchus atrifrons* S | *Gallinago stenura* S | *Picus vittatus* O |
| *Anarhynchus dealbatus* S | *Gallinula chloropus* W | *Ploceus manyar* O |
| *Anarhynchus leschenaultii* S | *Gelochelidon nilotica* W | *Ploceus philippinus* O |
| *Anas poecilorhyncha* W | *Geopelia striata* O | *Pluvialis fulva* S |
| *Anastomus oscitans* W | *Gerygone sulphurea* O | *Pluvialis squatarola* S |
| *Anhinga melanogaster* W | *Glareola maldivarum* S | *Poliolimnas cinereus* W |
| *Anthreptes malacensis* O | *Gracupica nigricollis* O | *Prinia flaviventris* O |
| *Anthus rufulus* O | *Halcyon pileata* O | *Prinia inornata* O |
| *Ardea alba* W | *Halcyon smyrnensis* O | *Pycnonotus aurigaster* O |
| *Ardea cinerea* W | *Helopsaltes certhiola* O | *Pycnonotus conradi* O |
| *Ardea coromanda* W | *Himantopus himantopus* S | *Pycnonotus goiavier* O |
| *Ardea intermedia* W | *Hirundo rustica* O | *Rhipidura javanica* O |
| *Ardea purpurea* W | *Hydroprogne caspia* W | *Rostratula benghalensis* S |
| *Ardeola bacchus* W | *Lanius collurioides* O | *Saxicola stejnegeri* O |
| *Ardeola speciosa* W | *Lanius cristatus* O | *Spilopelia chinensis* O |
| *Arenaria interpres* S | *Larus crassirostris* W | *Sterna hirundo* W |
| *Botaurus cinnamomeus* W | *Lewinia striata* W | *Sterna sumatrana* W |
| *Botaurus flavicollis* W | *Limosa lapponica* S | *Sternula albifrons* W |
| *Botaurus sinensis* W | *Limosa limosa* S | *Streptopelia tranquebarica* O |
| *Butorides atricapilla* W | *Lonchura atricapilla* O | *Sturnia sinensis* O |
| *Cacomantis merulinus* O | *Lonchura punctulata* O | *Tachybaptus ruficollis* W |
| *Calidris alba* S | *Lonchura striata* O | *Thalasseus bergii* W |
| *Calidris alpina* S | *Megalurus palustris* O | *Thinornis dubius* S |
| *Calidris canutus* S | *Merops leschenaulti* O | *Todiramphus chloris* O |
| *Calidris falcinellus* S | *Merops orientalis* O | *Treron curvirostra* O |
| *Calidris ferruginea* S | *Merops philippinus* O | *Treron vernans* O |
| *Calidris minuta* S | *Microcarbo niger* W | *Tringa brevipes* S |
| *Calidris pygmaea* S | *Milvus migrans* O | *Tringa erythropus* S |
| *Calidris ruficollis* S | *Mixornis gularis* O | *Tringa glareola* S |
| *Calidris subminuta* S | *Motacilla cinerea* O | *Tringa guttifer* S |
| *Calidris tenuirostris* S | *Motacilla tschutschensis* O | *Tringa nebularia* S |
| *Calliope calliope* O | *Muscicapa dauurica* O | *Tringa ochropus* S |
| *Centropus bengalensis* O | *Mycteria leucocephala* W | *Tringa stagnatilis* S |
| *Centropus sinensis* O | *Numenius arquata* S | *Tringa totanus* S |
| *Chalcoparia singalensis* O | *Numenius madagascariensis* S | *Turnix suscitator* O |
| *Chlidonias hybrida* W | *Numenius phaeopus* S | *Upupa epops* O |
| *Cinnyris ornatus* O | *Nycticorax nycticorax* W | *Xenus cinereus* S |
| *Cisticola juncidis* O | *Orthotomus atrogularis* O | *Zosterops simplex* O |
| *Copsychus saularis* O | *Orthotomus ruficeps* O |  |
| *Corvus macrorhynchos* O | *Orthotomus sutorius* O |  |

At 19 locality-days per set, the stationary and traveling lists contained an expected 27.8 and 28.0 shorebird species, respectively. The central 95% of differences between subsamples ranged from −4 to 4 species. An expected 4.7 shorebirds occurred only on the stationary list and 4.8 only on the traveling list. The total of 9.5 fell below the mean of 11.6 across locality-level label exchanges (range 8.3–15.5, Fig. 1). The corresponding total for all waterbirds was 19.3 compared with a mean of 21.2 (range 17.9–25.5). The original grouping thus gave little reason to attribute the differences in species identity to the protocol itself.

**Fig. 1.**
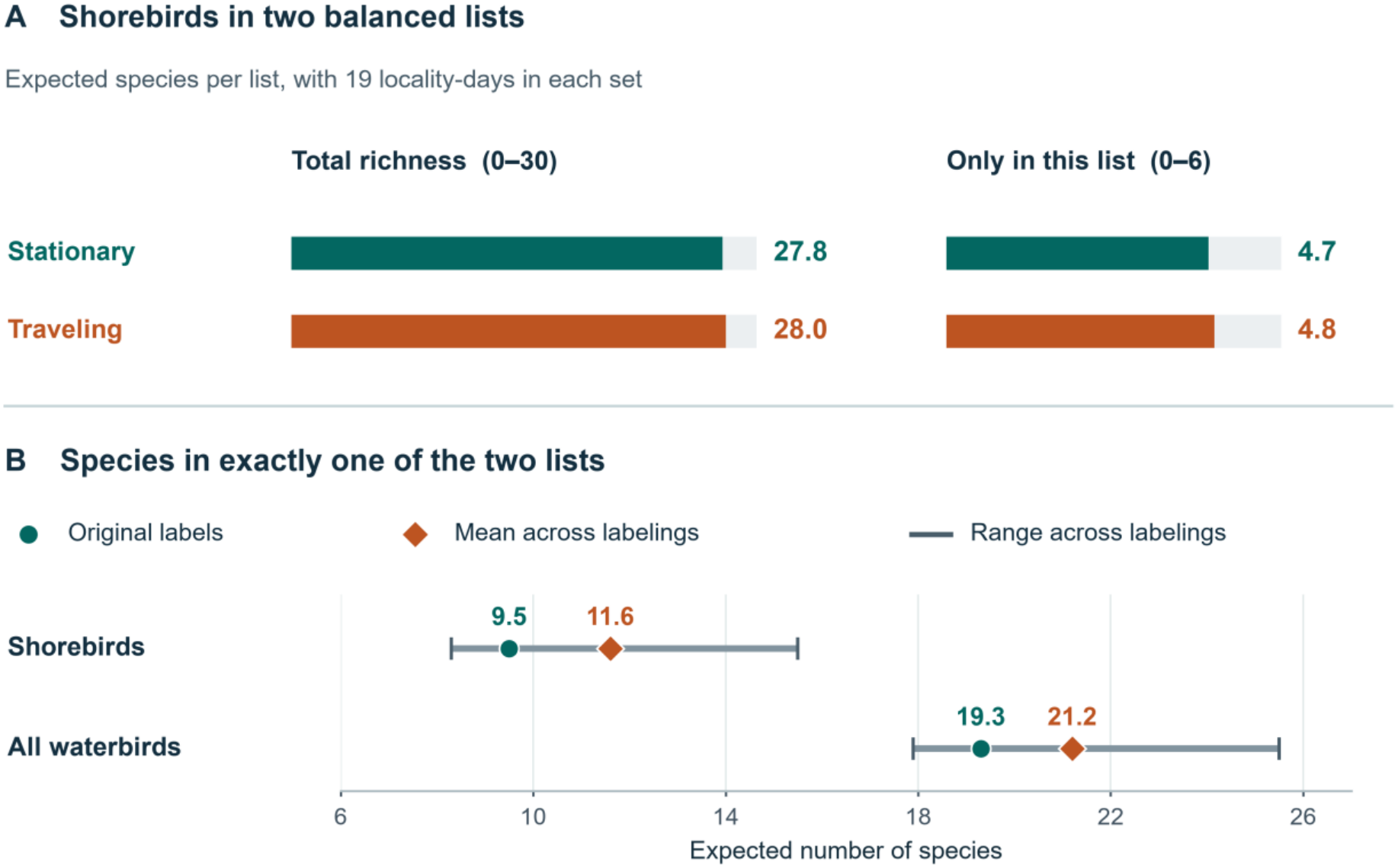
Shorebird richness and species recorded in only one balanced list at Can Gio. (A) Expected counts after balancing within 15 locality-years. The two bar groups use different scales. (B) For each group of birds, the horizontal line spans all 1,024 ways of retaining or exchanging labels at ten localities. The range is 8.3– 15.5 species for shorebirds and 17.9–25.5 for all waterbirds, including shorebirds. The ranges describe variation across label assignments.

When we omitted each shared locality in turn, the expected number of waterbirds unique to the stationary list ranged from 7.2 to 11.4 and the number unique to the traveling list from 8.7 to 14.5. Matching by month left just six locality-days per set at five localities, with four waterbirds unique to the stationary list and 14 to the traveling list (Table S15). The apparent asymmetry depended on which visits remained available for comparison.

Only four locality-days at three localities included both visit types. All four pairs shared an observer, but visits were sequential and started a median of 48 min apart. Each pooled list contained seven shorebirds, of which four were shared. Each of the six unshared species occurred on just one locality-day in those pairs. The wider date windows yielded five, six and seven pairs, respectively. Each step retained the earlier pairs and added only one. With the 90-min restriction, just five pairs remained at both 14 and 30 days. These overlapping samples provide little independent evidence about detection.

### 3.2 One site to revisit or several sites to compare?

In the full, unevenly sampled archive, three waterbirds occurred only on stationary checklists and 17 only on traveling checklists. Eleven of the latter recurred on at least two dates. Six occurred at two or more localities in at least two years (Tables S5–S6 and A3). These full-archive counts answer a different question from the balanced estimates in Fig. 1. They identify individual records that a field team can follow up.

Greater Painted-Snipe (*Rostratula benghalensis*) appeared only on stationary lists, on six dates at one locality over two years. A team could revisit that locality at different tidal stages to establish when the species uses it. Bar-tailed Godwit (*Limosa lapponica*) appeared only on traveling lists, on eight dates at seven localities over four years. Across all 46 single-locality exclusions and 53 separate contributor exclusions, records remained on at least six dates at six or more localities in at least three years. After we limited travel to 500 m and removed the busiest locality, only the godwit still met the two-locality and two-year criterion. This distribution makes it a candidate for comparisons among sites. Recurrence alone should not determine conservation priority. A single record, such as that of *Calidris pygmaea*, may warrant verification.

The transects yielded 51 taxa and 1,889 individual records. Thirty-six names matched the eBird list verbatim and one further match followed a documented taxonomic merger (Table A4). The transect survey covered accessible forest routes on six visits per transect, whereas the eBird records span eleven years across the reserve. Differences in list length therefore say little about the completeness of either inventory.

### 3.3 Locating gaps in survey effort

Stationary records fell in 16 of 756 cells on the original grid and 16 of 754 on the shifted grid. Both proportions round to 2.12%, yet the recorded cells shared only 5.75 km^2^ of their 26.25 km^2^ union (Jaccard overlap 0.219). The percentage describes cells containing a reporting location. It cannot tell us how much habitat an observer actually searched. The change in mapped area illustrates how grid placement affects spatial interpretation (Jelinski and Wu 1996).

Before adding survey points, field teams could check whether gaps persist across grid placements and inspect access, habitat and sightlines on the ground. At sites with traveling records alone, the first question is whether a stationary observer can see the same feeding or roosting habitat from a fixed point. A paired survey could then alternate visit order, match duration and time of day, and record tidal stage and encounter locations (see Liu et al. 2026 for a paired field comparison). Such visits could test whether the two protocols differ in detection.

The existing records help decide where to make that comparison.

## Supporting information

Supplementary material 1. Species records, field counts and sensitivity analyses (Excel)

Supplementary material 2. Python code for balanced comparisons and label exchanges (ZIP)

Supplementary material 3. Appendix A. Survey map, accumulation curves and additional analyses (PDF)

## Declarations

### Ethics approval

The field report records permission for the transect surveys from the Management Board of Protection and Special-use Forests of Ho Chi Minh City. Birds were recorded by sight and sound. The surveys involved no capture or handling. The eBird analysis used existing community-science records.

### Data availability

The Vietnam extract of the eBird Basic Dataset and Sampling Event Data (EBD_relOct-2026) is available by application at https://ebird.org/data/download. The eBird Data Access Terms of Use restrict redistribution of the original records (https://www.birds.cornell.edu/home/ebird-data-access-terms-of-use/). Supplementary material 1 provides species summaries, field counts by season and the taxonomic crosswalk (Data S1–S5). Supplementary material 2 contains the Python code for the balanced comparison and locality-level label exchanges. The script also summarizes repeat records for each waterbird unique to one set. It uses the eBird extract, the UNESCO Sites Navigator polygons for VNCa2000 and the species groups in Data S2. Earlier versions are available on bioRxiv under CC BY-NC-ND 4.0 at https://doi.org/10.64898/2026.12.10.772917.

### CRediT authorship contribution statement

Duc-Hoan Huynh: Resources, Supervision, Project administration. Bui Nguyen The Kiet: Methodology, Investigation. Dang Ngoc Hiep: Investigation, Data curation. Nguyen Minh Thanh: Investigation. Luong Thi Thu Thao: Investigation. Pham Son Bach: Investigation, Validation. Nguyen Dang Hoang Vu: Validation. Nguyen Thi Minh Hai: Validation and Writing – review & editing. Hoang-Dung Tran: Conceptualization, Methodology, Formal analysis, Visualization, Writing – original draft.

### Funding

The authors received no funding for this research.

### Competing interests

The authors declare no competing interests.

### Declaration of generative AI and AI-assisted technologies in the manuscript preparation process

The authors used OpenAI Codex and ChatGPT, Anthropic Claude and Google Gemini to assist with language editing, formatting, critical review and source checks. OpenAI Codex also assisted with Python code, condensing the manuscript and preparing Fig. 1. GPTInf was used to check English wording. The authors take responsibility for the final manuscript.

### Supplementary material

Supplementary material 1 (XLSX). Tables S1–S15, Figs. S1–S2, species frequencies, field counts, taxonomy, spatial methods and the Vam Sat comparison.

Supplementary material 2 (ZIP). Python code and input specifications for balanced comparisons, locality-level label exchanges and recurrence.

Supplementary material 3 (PDF). Appendix A. Transect map, accumulation curves, sampling checks and inventory comparisons (Figs. A1–A2 and Tables A1–A4).

## Acknowledgments

We thank the observers who contributed records to eBird, the Cornell Lab of Ornithology for granting access, and the Management Board and field team for their support with transect surveys.

## Notes

### Competing Interest Statement

The authors have declared no competing interest.

### Summary of Updates

This revision condenses the study into a Research Note. It clarifies what can be inferred from balanced checklists, adds a figure comparing the observed grouping with locality-level label exchanges, and moves the map, accumulation curves and supporting comparisons to Appendix A. The underlying dataset, species inventory and analysis code are unchanged. The revised byline places Duc-Hoan Huynh first, adds Nguyen Thi Minh Hai and designates Hoang-Dung Tran as corresponding author.

