## Supplementary material 2. Python code for balanced comparisons and label exchanges (ZIP) for "Using stationary and short-distance traveling eBird checklists to plan repeat waterbird surveys in a tropical mangrove reserve": balanced.py

```
"""Reproduce the Can Gio balanced comparison and locality-level label reference.

Run with Python 3.12, NumPy, shapely >= 2.1 and openpyxl:
python balanced.py Vietnam.zip zones.geojson "Supplementary material.xlsx"

Vietnam.zip is the authorized Vietnam EBD and sampling-event extract
(EBD_relOct-2026, Jan 2015 to Dec 2025). Supply the WGS84 UNESCO Sites
Navigator polygons for VNCa2000 (core, buffer and transition) as one GeoJSON
feature collection or their repaired union as one feature. The workbook
provides species groups in Data S2. Only pooled statistics are printed.
"""
import csv
import io
import json
import sys
from collections import Counter, defaultdict
from datetime import date, time
from math import comb
from pathlib import Path
from zipfile import ZipFile

import numpy as np
import openpyxl
import shapely
from shapely.geometry import shape


def study_domain(path):
    data = json.loads(Path(path).read_text(encoding="utf-8-sig"))
    features = data.get("features", [data])
    parts = []
    for feature in features:
        if feature.get("properties", {}).get("ID", "VNCa2000") != "VNCa2000":
            continue
        valid = shapely.make_valid(shape(feature["geometry"]))
        parts.extend(shapely.get_parts(valid))
    domain = shapely.union_all([part for part in parts if part.area > 0])
    if domain.is_empty:
        raise ValueError("Missing Can Gio geometry")
    shapely.prepare(domain)
    return domain


def records(archive, suffix):
    path, = [n for n in archive.namelist() if n.startswith("ebd_")
             and n.endswith(suffix) and ("_sampling" in n) == ("_sampling" in suffix)]
    with io.TextIOWrapper(archive.open(path), encoding="utf-8-sig", newline="") as stream:
        yield from csv.DictReader(stream, delimiter="\t", quoting=csv.QUOTE_NONE)


def select(archive, domain):
    groups = defaultdict(dict)
    for row in records(archive, "_sampling.txt"):
        protocol = row["PROTOCOL CODE"].strip().upper()
        if row["COUNTRY CODE"] != "VN" or protocol not in ("P21", "P22"):
            continue
        if row["ALL SPECIES REPORTED"] != "1":
            continue
        try:
            day = date.fromisoformat(row["OBSERVATION DATE"])
            x, y = float(row["LONGITUDE"]), float(row["LATITUDE"])
            duration = float(row["DURATION MINUTES"])
            party = float(row["NUMBER OBSERVERS"])
            start = time.fromisoformat(row["TIME OBSERVATIONS STARTED"][:5])
            if protocol == "P22" and not 0 < float(row["EFFORT DISTANCE KM"]) <= 1:
                continue
        except ValueError:
            continue
        if not (2015 <= day.year <= 2025 and 5 <= duration <= 180 and
                1 <= party <= 10 and party.is_integer()):
            continue
        if not shapely.contains_xy(domain, x, y):
            continue
        event = row["SAMPLING EVENT IDENTIFIER"]
        group = row["GROUP IDENTIFIER"].strip()
        if group.lower() in {"", "na", "nan", "none", "null"}:
            group = event
        groups[group][event] = (day, start, protocol, x, y, row["LOCALITY ID"])
    selected = {}
    for members in groups.values():
        if len({r[:5] for r in members.values()}) != 1:
            continue
        event = min(members)
        day, _, protocol, _, _, site = members[event]
        selected[event] = protocol, site, day
    return selected


def incidence(archive, selected):
    units = {"P21": defaultdict(set), "P22": defaultdict(set)}
    for protocol, site, day in selected.values():
        units[protocol][site, day] = set()
    for row in records(archive, ".txt"):
        event = row["SAMPLING EVENT IDENTIFIER"]
        if event not in selected or row["CATEGORY"] != "species" or row["APPROVED"] != "1":
            continue
        name = row["SCIENTIFIC NAME"].strip()
        if name:
            protocol, site, day = selected[event]
            units[protocol][site, day].add(name)
    return units["P21"], units["P22"]


def bird_groups(path):
    book = openpyxl.load_workbook(path, read_only=True, data_only=True)
    groups = defaultdict(set)
    for row in book["Data S2"].values:
        if len(row) > 4 and row[4] in ("shorebirds", "other_waterbirds", "other_birds"):
            groups[row[4]].add(row[1])
    book.close()
    groups["waterbirds"] = groups["shorebirds"] | groups["other_waterbirds"]
    return groups


def by_year(units):
    result = defaultdict(list)
    for (site, day), names in units.items():
        result[site, day.year].append(names)
    return result


def compare(stationary, traveling, taxa):
    """Return expected richness and exclusives in stationary, traveling order."""
    strata = [by_year(stationary), by_year(traveling)]
    shared = sorted(strata[0].keys() & strata[1].keys())
    sites = sorted({site for site, year in shared})
    names = sorted(taxa)
    absence = np.ones((len(sites), 2, len(names)))
    size = 0
    for key in shared:
        quota = min(len(side[key]) for side in strata)
        size += quota
        for j, side in enumerate(strata):
            days = side[key]
            frequency = Counter(n for day in days for n in day)
            denominator = comb(len(days), quota)
            absence[sites.index(key[0]), j] *= [
                comb(len(days) - frequency[n], quota) / denominator for n in names
            ]
    qs, qt = absence.prod(axis=0)
    unique = [float(((1-qs)*qt).sum()), float(((1-qt)*qs).sum())]
    # Exchange the two groups together across all years at each locality.
    # Averaging the two absence probabilities before taking the product
    # gives an independent algebraic check on the enumerated mean.
    totals = []
    for mask in range(2**len(sites)):
        swap = np.array([(mask >> i) & 1 for i in range(len(sites))], dtype=int)
        a = absence[np.arange(len(sites)), swap].prod(axis=0)
        b = absence[np.arange(len(sites)), 1-swap].prod(axis=0)
        totals.append(float(((1-a)*b+(1-b)*a).sum()))
    expected = 2 * (absence.mean(axis=1).prod(axis=0) - qs*qt).sum()
    assert np.isclose(np.mean(totals), expected)
    assert np.allclose(totals, totals[::-1])
    return dict(sites=len(sites), strata=len(shared), per_set=size,
                richness=[float((1-qs).sum()), float((1-qt).sum())],
                unique=unique, unique_total=sum(unique), patterns=len(totals),
                swap_mean=float(expected), minimum=min(totals), maximum=max(totals))


if __name__ == "__main__":
    with ZipFile(sys.argv[1]) as archive:
        selected = select(archive, study_domain(sys.argv[2]))
        stationary, traveling = incidence(archive, selected)
    groups = bird_groups(sys.argv[3])
    species = set().union(*stationary.values(), *traveling.values())
    if (len(selected), len(stationary), len(traveling)) != (170, 37, 122):
        raise ValueError("Check the EBD release, date range and reserve boundary")
    if species != groups["waterbirds"] | groups["other_birds"]:
        raise ValueError("Check taxonomy and workbook version")
    for label in ("shorebirds", "other_waterbirds", "waterbirds"):
        print(label, json.dumps(compare(stationary, traveling, groups[label]), indent=2))

    print("Waterbirds recorded in one full list only")
    for label, side, other in [("stationary", stationary, traveling),
                               ("traveling", traveling, stationary)]:
        exclusive = groups["waterbirds"] & (set().union(*side.values()) -
                                            set().union(*other.values()))
        for species in sorted(exclusive):
            hits = [key for key, names in side.items() if species in names]
            print(label, species, "dates", len({d for site, d in hits}),
                  "localities", len({site for site, d in hits}),
                  "years", len({d.year for site, d in hits}))
```
