## Supplementary material 3. Appendix A. Survey map, accumulation curves and additional analyses (PDF) for "Using stationary and short-distance traveling eBird checklists to plan repeat waterbird surveys in a tropical mangrove reserve"

### A1. How the inventory comparisons were made

**Transect inventory.** The ten 500-m transects near Rung Sac Road crossed planted mangrove (five), natural mangrove (two), a mixture of the two (L3) and shrubland or open regenerating vegetation (two). They covered forest compartments 5, 10, 11, 17 and 21 (Fig. A1). Observers recorded birds seen or heard within 20 m on each side, including birds in flight, between 07:00 and 11:00. The field team classified January and November 2023 and February 2024 as dry-season rounds and May and August 2023 and July 2024 as rainy-season rounds (Fig. S1).

**Field totals and names.** The species-by-season table contained 912 records of 41 species in the dry season and 977 of 40 in the rainy season. The field team classified 13 of 51 taxa as waterbirds. Printed totals for L2, L3 and L4 differed from the sums of the seasonal counts by −2, +1 and +1, respectively. We used the species-by-season table (Data S4). We counted exact matches before merging *Parus minor* into *Parus cinereus* (Cornell Lab of Ornithology 2024, Clements et al. 2026). Of 15 initial mismatches, this resolved one. Nine current names were absent from the filtered eBird list. Five names affected by possible splits require further review. Three candidate matches depend on the original identifications and are excluded from the documented total (Data S5, Tables S7 and A4).

**Vam Sat comparison.** The transects and the eBird archive shared 34 and 38 names, respectively, with the 57 taxa listed by Hieu et al. (2025). Only July 2024 coincided with one of the six survey months listed in the Results of that paper. Published information cannot establish whether individual encounters overlapped. We kept the surveys separate. Removing the single stationary checklist in July 2024 did not change the full-period species count or the 17 waterbirds recorded only on traveling lists.

**Equal sample size.** We held all 37 stationary locality-days fixed and repeatedly drew 37 of 122 traveling locality-days without replacement. Central 95% intervals used 9,999 draws (seed 330415). Accumulation curves used 999 random orderings per set (seed 330414, Fig. A2). The full sets shared 89 species. Five were restricted to stationary records and 57 to traveling records. Of these 57, 38 occurred in shared locality-years, including 12 of the 17 waterbirds (Table S8).

**Sample coverage.** We interpolated richness at the lower coverage rounded down to a whole percentage point for each group (Chao and Jost 2012, Chao et al. 2014, Hsieh et al. 2016). We resampled localities 1,999 times with replacement within each stratum of checklist availability (stationary, traveling or both), retaining all records at a selected locality (seed 330512). Both sets reached the target in 1,423 resamples for shorebirds and 1,003 for other waterbirds. Conditional central 95% intervals for traveling minus stationary richness were −3.8 to 10.8 and 0.7 to 14.1, respectively (Tables A2 and S10a).

**Habitat labels.** We examined 16 grid origins, three cell sizes, alternative eligibility rules and habitat thresholds using ESA WorldCover, Global Tidal Flat and Clark Labs pond data (Zanaga et al. 2022, Zhang et al. 2023, Clark Labs 2026). With the original grid, the percentage of cells with a stationary record varied from 0.63% at 0.5 km to 6.99% at 2 km (Tables S1–S3, Fig. S2).

### A2. Transect locations and species accumulation

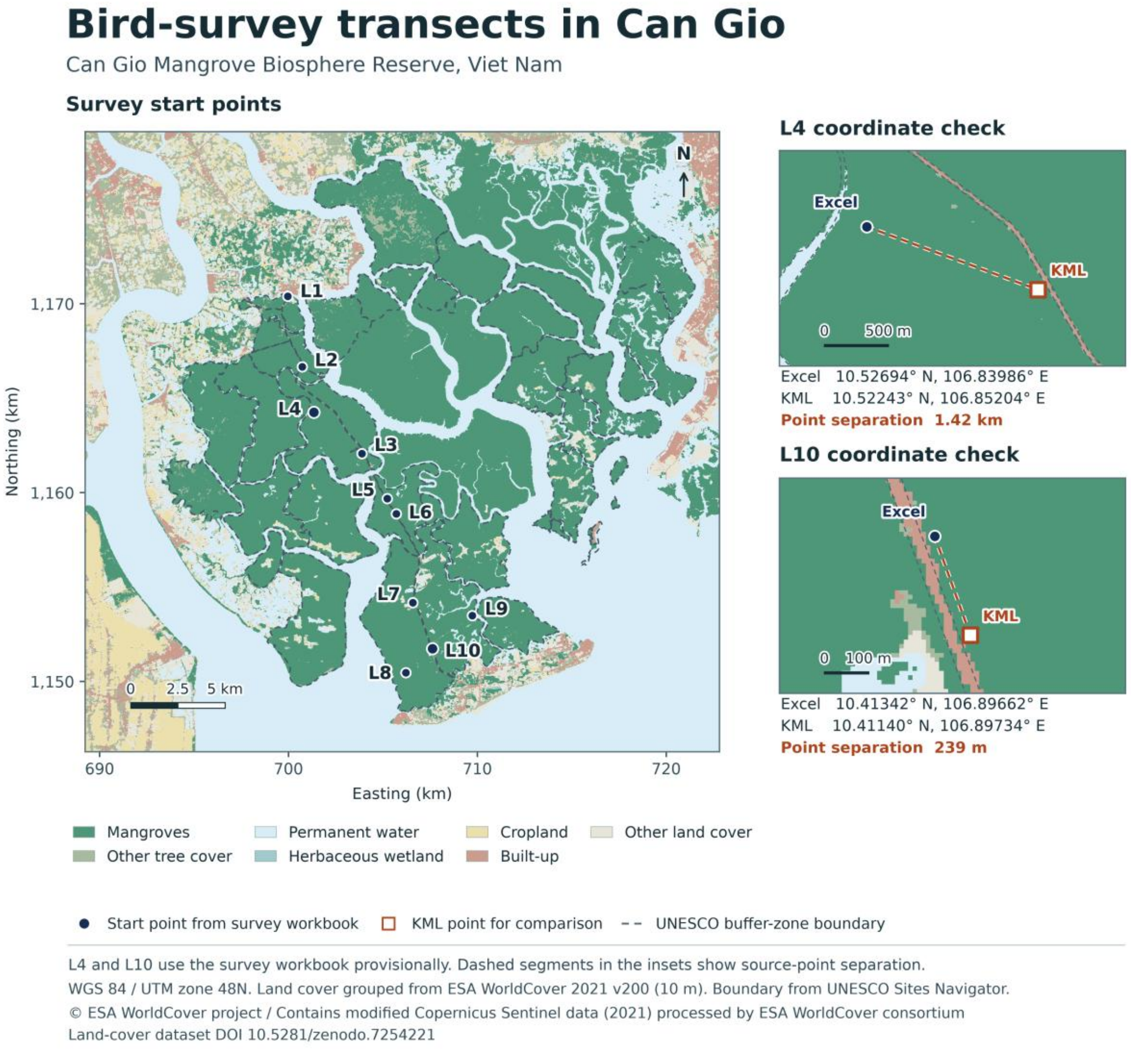


Fig. A1. Starting points of the ten bird survey transects in the buffer zone of Can Gio Mangrove Biosphere Reserve. Insets compare the starting points of L4 and L10 in the spreadsheet and the KML file. Great-circle distances between the two positions are 1.42 km and 239 m, respectively. The main map uses the spreadsheet positions. Map sources: survey records, ESA WorldCover 2021 v200 and UNESCO Sites Navigator.

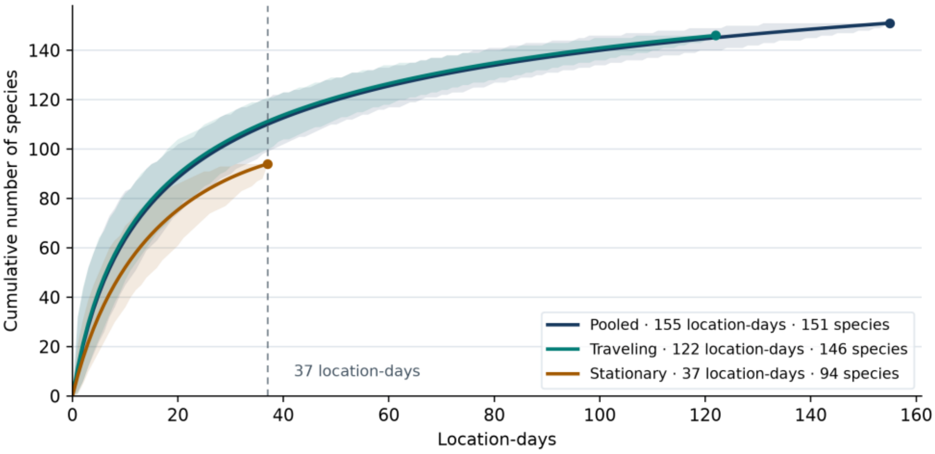


Fig. A2. Species accumulation by locality-day (labeled “location-days” in the graph) for stationary checklists, traveling checklists and the full pooled eBird sample. Solid lines show the expected number of species under sampling without replacement. Shaded areas are 95% central intervals from 999 random orderings of the units in each set. The vertical line marks the common sample size of 37 locality-days.

**What changes at equal sample size?** At 37 locality-days, the traveling subsamples contained an expected 111.2 species against 94 on the fixed stationary list. Most of this difference arose outside the waterbird groups. Expected shorebird richness in the traveling subsamples was 29.4 compared with 30 on the stationary list. For other waterbirds the corresponding counts were 24.0 and 24. The traveling samples were nevertheless expected to add 3.9 shorebirds and 5.6 other waterbirds (Table A1). This comparison holds the entire stationary inventory fixed. It differs from the main analysis, which balances both sets within locality-years.

**How much did the checklist sets overlap?** The sets shared 11 localities, 15 locality-years, six locality-year-months and four locality-days. Sørensen dissimilarity across the full lists was 0.258, comprising 0.053 turnover and 0.205 nestedness (Baselga 2010). Median checklist duration was 30 min for stationary visits and 31 min for traveling visits. Median party sizes were one and two observers. Median traveling distance was 0.5 km.

**What do the paired visits establish?** In three of the four same-day pairs, the traveling visit started first. Median summed duration per locality-day was 8.5 min for stationary and 21 min for traveling visits. Three pairs shared no waterbird species within the pair. Pooled across pairs, seven waterbirds were shared, six occurred only on stationary lists and 14 only on traveling lists. The three new pairs added by the 7-, 14- and 30-day windows contributed, respectively, 8 versus 0, 0 versus 14 and 1 versus 0 waterbirds unique to a visit within each new pair (Tables S13–S14).

**How stable were repeat records?** Across the 46 separate locality exclusions, 11–17 waterbird species remained unique to the traveling set. Of these, 8–11 recurred on at least two dates and 3–6 met the two-locality and two-year criterion. Across the 53 contributor exclusions these ranges were 15–17, 5–11 and 3–6. All six species meeting the locality and year criterion in the full traveling set retained it after nearby localities were merged at 250 m or 500 m (Tables S9 and S12).

### A3. Additional comparisons

Table A1. Species richness at equal sample size and recurrence of species added by traveling checklists.

| Bird group | Stationary species | Traveling species at 37 locality-days | Expected added species at 37 locality-days | Observed added species | Added on ≥2 days | Added at ≥2 localities and ≥2 years |
|---|---|---|---|---|---|---|
| Shorebirds | 30 | 29.4 (24–34) | 3.9 (2–6) | 7 | 4 | 2 |
| Other waterbirds | 24 | 24.0 (19–29) | 5.6 (3–9) | 10 | 7 | 4 |
| Other birds | 40 | 57.7 (51–65) | 22.6 (17–29) | 40 | 24 | 14 |

Values in parentheses are 95% central intervals from 9,999 random subsamples. Observed numbers of added species were calculated from all 122 traveling locality-days, using the list from the 37 stationary locality-days as the reference.

Table A2. Expected species richness when the two checklist sets are standardized to the same estimated sample coverage.

| Group | Common sample coverage | Stationary species | Traveling species | Stationary locality-days | Traveling locality-days |
|---|---|---|---|---|---|
| All species | 92% | 93.7 | 110.1 | 36.6 | 35.8 |
| Shorebirds | 90% | 29.6 | 25.8 | 35.5 | 22.2 |
| Other waterbirds | 97% | 23.9 | 30.1 | 36.1 | 87.6 |
| Other birds | 88% | 39.5 | 52.0 | 35.5 | 27.5 |

Coverage targets were set separately for each bird group. Sample sizes in locality-days may take decimal values because of interpolation.

Table A3. Number of added waterbird species when the distance limit is changed or the locality with the most traveling locality-days is removed.

| Traveling checklist set | Checklist | Locality-days | Added waterbirds | On ≥2 days | At ≥2 localities and ≥2 years |
|---|---|---|---|---|---|
| All traveling ≤1 km | 133 | 122 | 17 | 11 | 6 |
| Traveling ≤500 m | 69 | 64 | 14 | 5 | 3 |
| Most-visited traveling locality removed | 110 | 101 | 11 | 8 | 3 |
| ≤500 m and most-visited locality removed | 58 | 53 | 9 | 4 | 1 |

Table A4. Number of matching names between the transect survey list of 51 taxa and the eBird list, by time window and nomenclatural treatment.

| eBird period | Locality-days | eBird species | Verbatim matches | Documented merger | Conditional conversion |
|---|---|---|---|---|---|
| 2015–2025 | 155 | 151 | 36 | 37 | 40 |
| 2023–2024 | 70 | 128 | 34 | 35 | 38 |
| Six field months | 12 | 78 | 27 | 28 | 30 |
| Field months, excl. July 2024 | 11 | 76 | 27 | 27 | 29 |
| Full period, excl. July 2024 | 154 | 151 | 36 | 37 | 40 |

The field list was held constant in all comparisons. The fourth row excludes July 2024 from the six field months and the fifth excludes it from the full period. Conditional matches depend on confirmation of candidate identifications from the original field evidence.
